# Enhanced Proteasome-Mediated Degradation of SGK1 Protects Against Cardiac Hypertrophy

**DOI:** 10.64898/2026.12.01.770680

**Authors:** Erik A. Blackwood, Lauren F. MacDonnell, Donna J. Thuerauf, Alina S. Bilal, Scott A. Hahn, Sean N. Noudali, Sukriti Bagchi, Amy Cai, Victoria B. Murray, Abbey E. Mahnke, Saeed Seyedmohammad, Lionel D. Watkins, Esha Dua, Jeffrey J. Saucerman, Jennifer Van Eyk, Shirin Doroudgar, Christopher C. Glembotski

## Abstract

**Background:** Serum and glucocorticoid-induced kinase 1 (SGK1) expression is increased in heart failure (HF) and overexpression of SGK1 in mouse hearts promotes cardiac hypertrophy. Endoplasmic reticulum-associated degradation (ERAD) is a specialized form of protein degradation that canonically facilitates proteasome-mediated degradation of ER proteins. Recently, we identified a non-canonical role for ERAD in degrading SGK1, which is not an ER protein. In this way, ERAD decreased pressure overload-induced cardiac hypertrophy. However, whether increasing degradation of SGK1 can be implemented as a potential therapy to treat cardiac hypertrophy remains unknown.

**Methods:** Here, SGK1^fl/fl^ mice were used to generate a novel cardiac myocyte-specific knockout of SGK1 (SGK1cKO) in mice which were subjected to transverse aortic constriction (TAC)-induced cardiac hypertrophy. Primary cardiac myocytes treated with the growth agonist, phenylephrine, were used to mechanistically examine the effects of SGK1 and its degradation by ERAD.

**Results:** SGK1cKO mice were protected from pressure overload-induced cardiac hypertrophy. Interestingly, both wild-type SGK1 and constitutively active SGK1 were rapidly degraded in an ERAD-dependent manner in cardiac myocytes, while kinase dead SGK1 was resistant to degradation, implying that SGK1 must be active to be degraded. Mechanistically, SGK1 was found to interact with glucocorticoid-inducible leucine zipper (GILZ) in cardiac myocytes in the presence of phenylephrine. Moreover, overexpression of GILZ decreased SGK1 degradation and increased its pro-hypertrophic effects. We designed a synthetic SGK1 mimetic peptide (SGK1-pep) with the goal of interrupting GILZ interaction with SGK1, thus fostering increased SGK1 degradation. Systemic administration of SGK1-pep to mice decreased SGK1 levels and protected against cardiac remodeling and heart failure (HF) in response to TAC.

**Conclusions:** SGK1 is a pro-growth kinase required for pressure overload-induced cardiac hypertrophy. GILZ binding to SGK1 impairs ERAD-mediated degradation of SGK1, thus exacerbating cardiac myocyte hypertrophy. Disruption of GILZ binding to SGK1 enhanced SGK1 degradation and protected against TAC-induced cardiac hypertrophy.

## Introduction

Despite major advances in therapeutic development over the last four decades targeting the acute lethality of cardiovascular disease (CVD), chronic unabated symptoms of CVD lead to heart failure (HF), which remains a major clinical burden^1–3^. The risk for HF development continues to rise at alarming rates where now, one in every four individuals in the United States will develop HF sometime in their lifetime, which is also associated with a continued increase in HF-related mortality^3^. This further emphasizes the need for targeted preventative and therapeutic strategies supported by enhanced understandings of the mechanisms contributing to chronic pathological cardiac remodeling and functional decline.

HF is associated with increases in left ventricular (LV) load-induced cardiac hypertrophy, which is distinct from the hypertrophic remodeling in the heart in response to physiological stressors (e.g. exercise)^4^. While initially considered adaptive and compensatory by sustaining cardiac output in response to prolonged increases in cardiac afterload and LV developed pressures, this concept has recently been called into question as this pathological remodeling initiates a cellular signaling cascade that promotes a weakened state and impaired cardiac contractility^5, 6^. Thus, there is a growing need for a deeper knowledge of the molecular mechanisms that contribute to these signaling cascades responsible for pathological cardiac hypertrophy.

A major contributor to cardiac hypertrophy and HF is the accumulation of cytotoxic misfolded protein aggregates in the endoplasmic reticulum (ER)^7–9^. In response to pathophysiological stimuli such as CVD, the ER is challenged to maintain cellular protein homeostasis, or proteostasis, by eliminating these misfolded proteins via an evolutionarily conserved process termed, ER-associated degradation (ERAD)^10,11^. Canonically, ERAD recognizes misfolded proteins located in the ER lumen or membrane as substrates for proteasome-mediated degradation^12–14^. We recently described a novel non-canonical function of ERAD in the heart that recognizes the cytosolic pro-growth kinase, serum and glucocorticoid-induced kinase 1 (SGK1), for proteasome-mediated degradation through a process we termed “ERAD-Out”^10^. This degradation of SGK1 could be a means to protect against pressure overload-induced cardiac hypertrophy. However, whether SGK1 is required for the development of cardiac hypertrophy and determining if proteasome-mediated SGK1 degradation can be improved as a therapeutic approach for HF remains unexplored.

## Methods

### Data availability

The authors declare that all data that support the findings of this study are available within the article and its Supplemental Material. The data, analytical methods, and study materials will be made available to other researchers for purposes of reproducing the results or replicating the procedures.

### Laboratory animals

The research reported in this article has been reviewed and approved by the University of Arizona Institutional Animal Care and Use Committee (IACUC) and conforms to the Guide for the Care and Use of Laboratory Animals published by the National Research Council.

### Statistics

For studies involving TAC, cohort sizes were based on a predictive power analysis to achieve 80% power at the 5% error rate using G*Power 3.1.9.3. Cell culture experiments were performed with at least three cultures for each treatment. Shapiro-Wilk tests were performed to examine data normality. Two-group comparisons were performed using Student’s unpaired t test, and all multiple group comparisons were performed using a one-way ANOVA with a Tukey’s multiple comparisons test post-hoc analysis. All analyses were performed using Prism 10.0e. mRNA and protein expression levels were normalized to either glyceraldehyde 3-phosphate dehydrogenase (GAPDH) or *β*-Actin levels. Where appropriate, a linear transformation was performed to set the result of control group (usually Con Sham or Vehicle) to 1, by dividing each group with the average obtained for their control group. Data are represented as mean with all error bars indicating ± SEM. *, **, ***, ^#^ p<0.01 versus respective control and independent group as detailed in the respective figure legend.

## Results

### SGK1 is Required for Cardiac Hypertrophy

We recently identified SGK1 as a novel substrate for proteasome-mediated degradation by ERAD in the heart; this degradation mechanism serves as a means to regulate SGK1 levels and, potentially, its pro-hypertrophic effects. We previously observed that the ERAD-mediated degradation of SGK1 was impaired in primary adult mouse ventricular myocytes (AMVM) isolated from mice subjected to TAC, suggesting that impaired SGK1 degradation might increase the effects of SGK1 on cardiac hypertrophy in these pathological settings^10^. Despite these findings, there have been no studies on the effects of cardiac-specific SGK1 deletion on pathological cardiac hypertrophy. Accordingly, we obtained SGK1^fl/fl^ mice^15^ and intravenously administered either AAV9-Control or AAV9-cTnT-Cre, the latter of which utilizes the promoter of the cardiac myocyte-specific gene, cardiac troponin T, to enable specific expression of Cre-recombinase and subsequent SGK1 gene excision selectively in cardiac myocytes (SGK1cKO)^16^. Four weeks after AAV9 administration, SGK1 knockout was assessed and validated via qRT-PCR in isolated AMVM **(Figure S1A)** and immunoblot (IB) in LV extracts **(Figure 1A)**. Control and SGK1cKO mice were subjected to sham or TAC surgery and monitored for 6 weeks **(Figure 1B)**. Cardiac structural and functional analyses via echocardiography and cardiac magnetic resonance imaging (cMRI) demonstrated that compared to sham, control mice subjected to TAC had impaired ejection fraction (EF), global longitudinal strain (GLS), and diastolic performance (E/e’) while promoting LV dilatation (LVIDd) and overt cardiac remodeling (LV remodeling index; LVRI) as shown in **Figure 1C-G**. Cardiac four-chamber cMRI was used to assess left atrial contractility, measured by fractional area of change during peak atrial systole and diastole (LAFAC), which demonstrated that control mice with TAC had poor atrial contractility indicative of congestion observed with HF **(Figure 1H)**. Remarkably, SGK1cKO abrogated all of the observed functional and structural deficits in response to TAC-HF **(Figure 1C-H)**, despite high-frequency Doppler measurements between the innominate and left carotid arteries demonstrating consistent and identical pressure gradients in all mice subjected to TAC. Similarly, invasive LV hemodynamics was used at the termination of the experiment to generate pressure-volume loops which showed improved markers of systolic and diastolic indices as well as decreased LV filling pressures in SGK1cKO mice **(Figure S1B-G)**.

**Figure 1.**
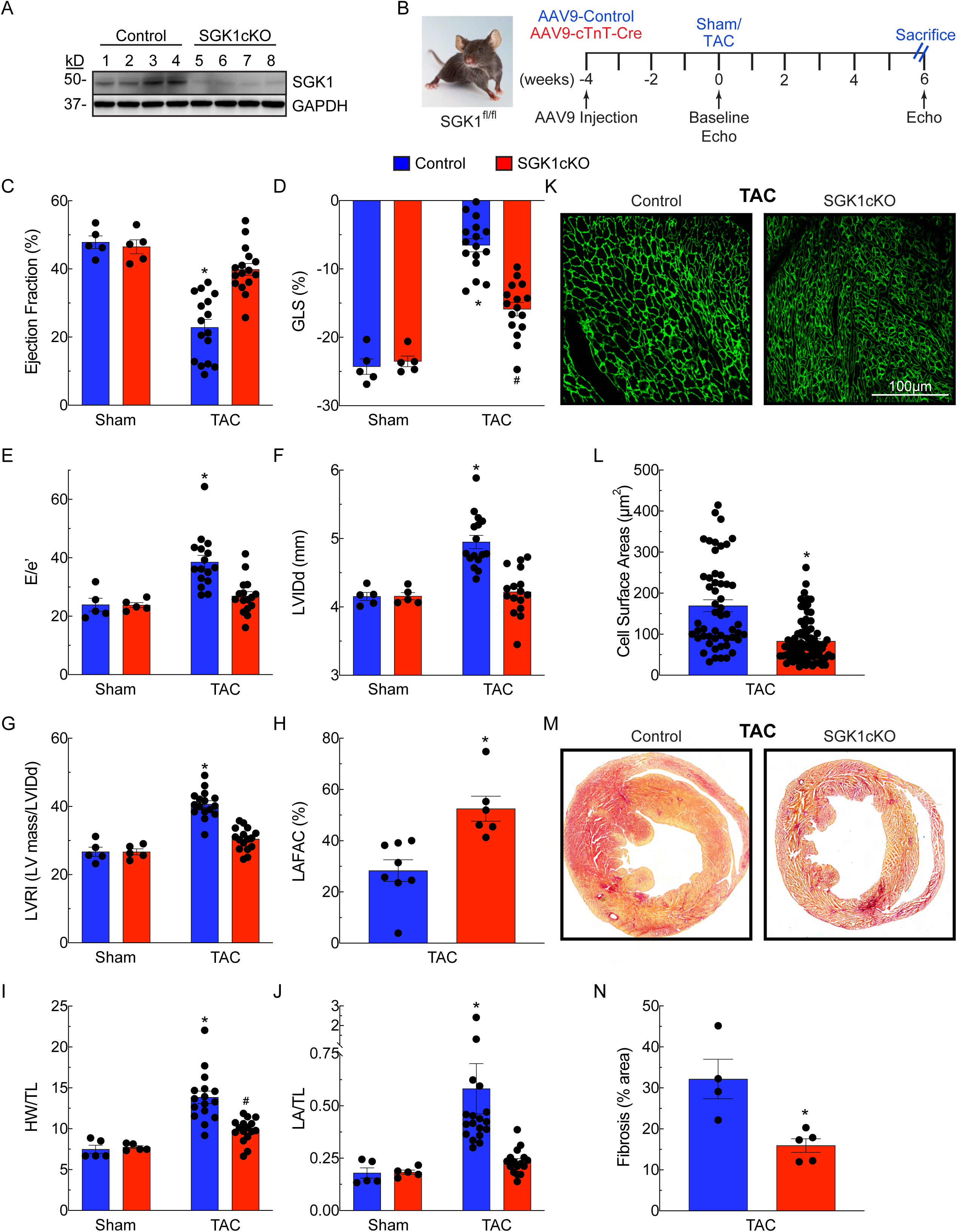
SGK1 is required for pathological cardiac hypertrophy. (A) Immunoblot (IB) for SGK1 in mouse hearts 6 weeks after TAC. (B) Experimental schematic of AAV injection and cardiac function analysis by echocardiography after sham or TAC. (C – G) Echocardiographic parameters 6 weeks after sham or TAC of ejection fraction (C), global longitudinal strain, GLS (D), Pulsed wave and tissue Doppler at the mitral annulus, E/e’ (E), left ventricular internal diameter during diastole, LVIDd (F), and LV remodeling index (G). Bar graph shows mean ± SEM; n=5-16 mice per group. * and # p<0.01 versus respective sham and statistically independent group across all cross-compared data as determined by ANOVA with Tukey’s multiple comparisons test. (H) Left atrial fractional area of change (LAFAC) as measured by cardiac MRI 6 weeks after TAC. Bar graph shows mean ± SEM; n=7-8 mice per group. * p<0.01 versus Control TAC as determined by unpaired t test. (I, J) Gravimetric measurement ratios of heart weight to tibia length, HW/TL (I) and left atria to tibia length, LA/TL (J). Bar graph shows mean ± SEM; n=5-16 mice per group. * and # p<0.01 versus respective sham and statistically independent group across all cross-compared data as determined by ANOVA with Tukey’s multiple comparisons test. (K, L) Representative immunohistochemistry of LV sections in mouse hearts 6 weeks after TAC for the cell surface protein, Laminin (green), and the calculated cross-section area (CSA; n=50, from 4-5 hearts/group). Bar graph shows mean ± SEM. * p<0.01 versus Control TAC as determined by unpaired t test. (M) Representative immunohistochemistry of LV sections in mouse hearts 6 weeks after TAC for interstitial fibrosis using Picrosirius red. (N) Fibrotic area (n=4-5 hearts/group from 5 random fields per heart). Bar graph shows mean ± SEM. * p<0.01 versus Control TAC as determined by unpaired t test.

Blinded gravimetric measurements and immunohistochemistry analysis demonstrated that while in control hearts TAC promoted robust increases in both whole heart and dissected left atrial hypertrophy, cardiac myocyte cell surface area and fibrotic remodeling, SGK1cKO mouse hearts were significantly protected against these markers of pathological cardiac remodeling **(Figure 1I-N)**. Finally, at the molecular level, after TAC control mice exhibited increased LV transcript levels of pathology-associated genes, such as *Nppa*, *Nppb*, *Myh7*, *Col1a1* and reduced levels of *Atp2a2*, an indicator of HF. However, coordinate with the protection observed at the functional level in SGK1cKO mice, these transcript markers were significantly attenuated in LV extracts from SGK1cKO mice **(Figure S1H)**.

We also examined the effects of SGK1 gain-of-function in mouse hearts by generating two novel AAV9 constructs that express FLAG-tagged point mutants of SGK1 that render it either constitutively active, where serine 422 has been mutated to aspartate (SGK1^CA^), or kinase dead, where lysine 127 has been mutated to methionine, rendering it incapable of PI3K-mediated activation (SGK1^KD^)^17^. IB of LV extracts confirmed equal expression of FLAG-SGK1^CA^ and FLAG-SGK1^KD^ as well as activation status where phosphorylation of the downstream mTORC1 target, 4EBP1, was used as a readout for SGK1 activity **(Figure 2A; Figure S1I & S1J)**. Mice were treated with AAV9-Control, AAV9-SGK1^CA^ or AAV9-SGK1^KD^ and subjected to sham or TAC surgery and monitored longitudinally for 6 weeks **(Figure 2B)**. While TAC increased cardiac hypertrophy and impaired systolic and diastolic function, this was significantly worsened in SGK1^CA^ mice, but not in SGK1^KD^ mice **(Figure 2C-E)**, implicating the kinase activity of SGK1 as being required for pathological cardiac hypertrophy in response to TAC. Thus, SGK1 promotes pathological cardiac remodeling in the heart via acting as a kinase.

**Figure 2.**
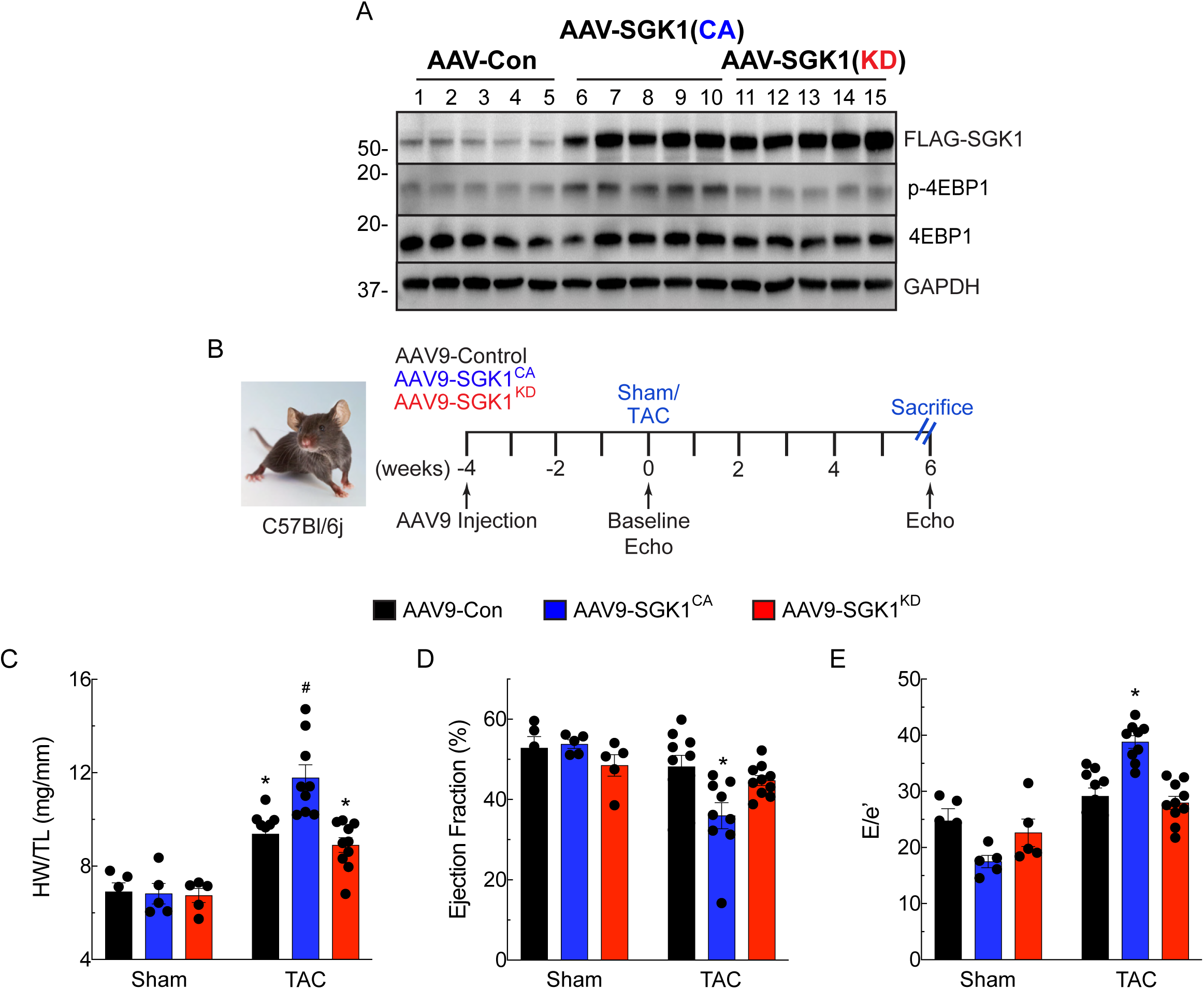
SGK1 regulates a pro-hypertrophic phosphoproteome. (A) IB of LV extracts of mouse hearts 4 weeks after AAV injection for expression of SGK1 or mTORC1 phosphorylation targets. (B) Experimental schematic of AAV injection and cardiac function analysis by echocardiography after sham or TAC. (C) Gravimetric measurement ratio of HW/TL 6 weeks after sham or TAC. (D,E) Systolic, ejection fraction (D) and diastolic function, E/e’ (E) as measured by echocardiography 6 weeks after sham or TAC. Bar graph shows mean ± SEM; n=5-10 mice per group. * and # p<0.01 versus respective sham and statistically independent group across all cross-compared data as determined by ANOVA with Tukey’s multiple comparisons test.

### Activation of SGK1 is Required for its Proteasome-Mediated Degradation

Previously, we’ve demonstrated that under physiologic conditions, SGK1 localizes to the cytosolic face of the ER in cardiac myocytes where it interacts with the ER-transmembrane E3 ubiquitin ligase, HRD1, which ubiquitylates SGK1 and thus facilitates its proteasome-mediated degradation by ERAD^10^. Many serine/threonine kinases are susceptible to proteasome-mediated degradation as a means to regulate their signaling effects^18^. In fact, initiation of the proteasome-mediated degradation process is often triggered by activation and phosphorylation of the affected protein kinases. We hypothesized that such a regulatory mechanism may exist for SGK1 and if so, would assist us in determining the regulatory mechanism of proteasome-mediated degradation of SGK1. To test this, we infected primary neonatal rat ventricular myocyte (NRVM) with newly generated adenoviruses (AdV) encoding the FLAG-SGK1^CA^ and FLAG-SGK1^KD^ constructs described above and treated them with the proteasome inhibitor, bortezomib (BZ) for 4-hours or, separately, assessed their rates of degradation after a time course of cycloheximide (CHX) treatment to arrest nascent protein translation. Remarkably, while FLAG-SGK1 and FLAG-SGK1^CA^ levels dramatically increased upon BZ treatment, indicating that in the absence of BZ they are susceptible to rapid proteasome-mediated degradation, FLAG-SGK1^KD^ levels were unaffected by BZ, indicating that it is not susceptible to proteasome-mediated degradation **(Figure 3A-C)**. Consistent with this finding, FLAG-SGK1 and FLAG-SGK1^CA^ were rapidly degraded after CHX treatment, while FLAG-SGK1^KD^ was much more slowly degraded **(Figure S2A-C)**. To determine whether the kinase activity of SGK1 accelerates its degradation via ERAD, we assessed the ability of each form of SGK1 to interact with, and be ubiquitylated by the ER transmembrane E3 ubiquitin ligase, HRD1. HRD1 coimmunoprecipitated (IP) with FLAG-SGK1, migrating at both its expected molecular weight **(Figure 3D lanes 3 and 4 “IP; HRD1; 1”)** and as a macromolecular complex with a molecular mass approximating HRD1 and SGK1 together **(Figure 3D lanes 3 and 4 “IP; HRD1; 2”)**. The amount of FLAG-SGK1^CA^ that co-immunoprecipitated with HRD1 was similar to that seen with FLAG-SGK1 **(Figure 3D lanes 7 and 8)**. However, FLAG-SGK1^KD^ exhibited a dramatically increased interaction with HRD1 **(Figure 3D lanes 5 and 6)**, as well as increased ubiquitylation **(Figures 3D “UBQ”)**. Quantification of the amount of HRD1 co-immunoprecipitated with SGK1 and the amount of ubiquitylation of SGK1 normalized to both the respective FLAG-SGK1 “IP” input and relative “Extract” (see “Immunoprecipitation Quantification” in Methods) showed that compared to SGK1 and SGK1^CA^, SGK1^KD^ exhibited greater interaction with HRD1 and increased ubiquitylation **(Figure 3E & 3F)**. To determine whether these differences were due to increased proteasome-mediated degradation of FLAG-SGK1 and SGK1^CA^, we examined the effects of BZ treatment on each form of SGK1. While FLAG-SGK1^KD^ levels, again, were unaffected by BZ **(Figure 3G “Extract” & 3H)** and did <u>not</u> exhibit BZ-dependent increases in its interaction with HRD1 or ubiquitylation, the BZ dependence of the interaction with HRD1 and ubiquitylation was significantly greater for FLAG-SGK1 and FLAG-SGK1^CA^ **(Figure 3G-K)**. These findings imply that the kinase activity of SGK1 is required for its ubiquitylation by HRD1, as well as for its proteasome-mediated degradation. However, this still begs the question of how, despite its increased activity, the degradation rate of SGK1 is impaired in cardiac myocytes with TAC.

**Figure 3.**
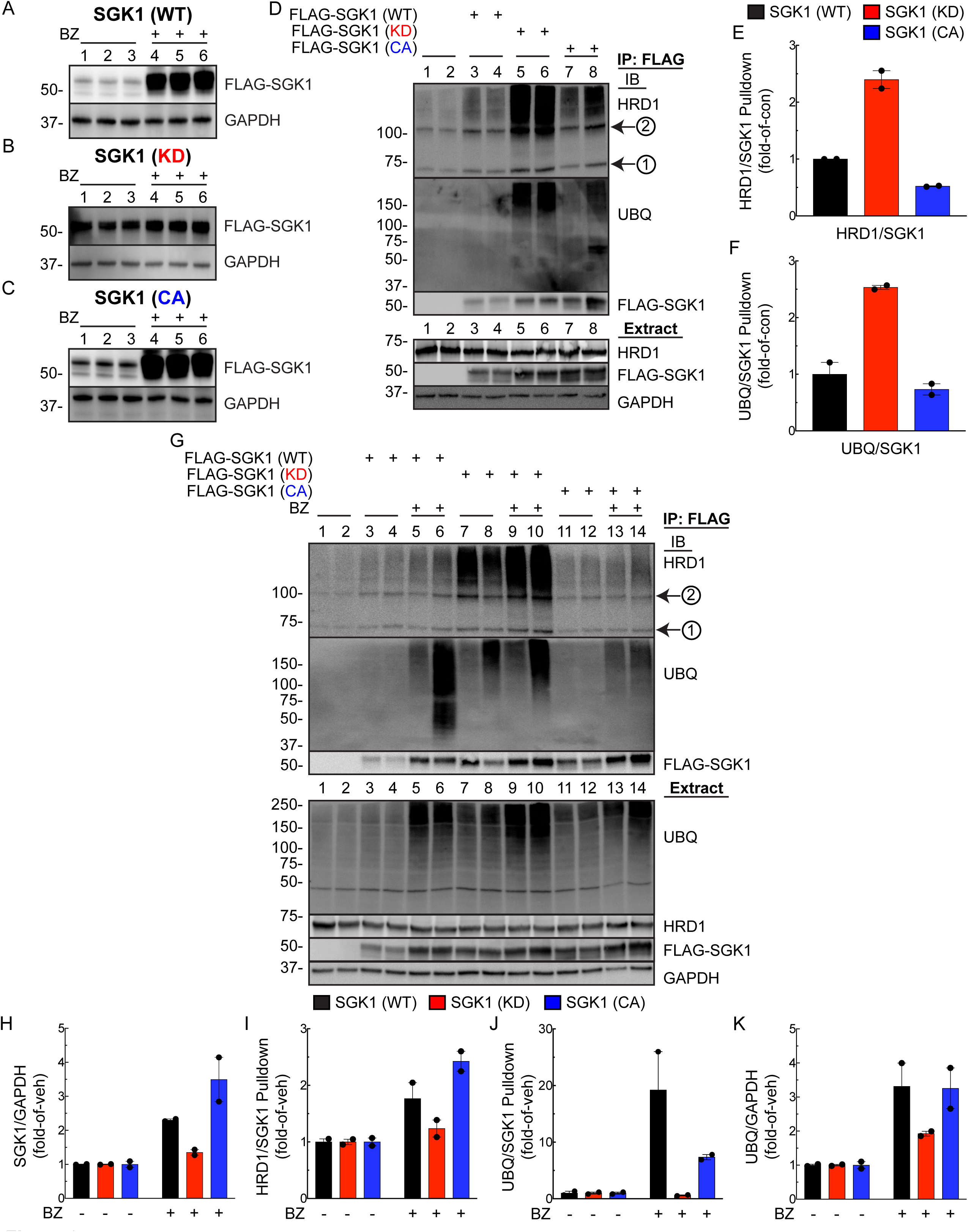
SGK1 is rapidly degraded by ERAD in its active kinase state. (A – C) IB of neonatal rat ventricular myocytes (NRVM) infected with AdV-FLAG-SGK1 and treated with bortezomib (BZ) for 4 hours. (D) IB of NRVM infected without or with AdV-FLAG-SGK1. Cell extracts were subjected to FLAG immunoprecipitation (IP) followed by SDS-PAGE and HRD1, ubiquitin (UBQ), or FLAG IB. Note that HRD1 was detected at both its molecular weight (IP; HRD1; 1) and as a macromolecular complex with FLAG-SGK1 after FLAG IP (IP; HRD1; 2). (E, F) Densitometry quantifications of IB in panel D to analyze the HRD1 (E) or UBQ (F) interaction with SGK1 after FLAG IP. (G) IB of NRVM infected without or with AdV-FLAG-SGK1 and treated with BZ for 4 hours. Immunoprecipitated material and cell extracts were subjected to FLAG IP followed by SDS-PAGE and HRD1, UBQ, or FLAG IB. (H – J) Densitometry quantifications of IB in panel G to analyze the expression in the cell extract of FLAG-SGK1 (H), HRD1 (I) or UBQ/SGK1 (J), or UBQ/GAPDH as shown.

### GILZ Decreases the Degradation of SGK1

While ERAD-mediated degradation of SGK1 is impaired in HF, the mechanism of this impairment, and how it affects myocardial growth during pressure overload remain unclear. A previous study in renal epithelial cells showed that the aldosterone- and glucocorticoid-inducible leucine zipper protein, GILZ, can interact with SGK1, which diverts SGK1 away from the ER, thus decreasing its degradation by ERAD and potentiating the downstream effects of SGK1 in that cell type^19, 20^. We hypothesized that in the heart, GILZ might interact with SGK1, diverting it away from the ERAD machinery in cardiac myocytes, thus impairing SGK1 degradation by non-canonical ERAD and increasing its contribution to pressure overload-induced cardiac hypertrophy **(Figure 4A)**. To test this hypothesis, we examined whether SGK1 and GILZ interact in cardiac myocytes. Accordingly, NRVM were infected with AdV-FLAG-SGK1 and AdV-GILZ followed by FLAG IP of SGK1 and GILZ IB. As shown in **Figure 4B**, FLAG-SGK1 and GILZ co-immunoprecipitated, consistent with their interaction. And, to support the in vivo relevance of this finding, as we’ve previously seen with SGK1, GILZ expression was increased after TAC **(Figure S2D)**. Next, to assess whether GILZ alters ERAD-mediated degradation of SGK1 in cardiac myocytes, NRVM were infected with AdV-FLAG-SGK1 and subjected to CHX treatment in the context of GILZ knockdown with siRNA or overexpression with AdV-GILZ. FLAG-SGK1 degradation was significantly enhanced upon GILZ knockdown **(Figure 4C & 4D)** and dramatically slowed upon GILZ overexpression **(Figure 4E & 4F)**. To further examine the characteristics of the interaction between SGK1 and GILZ, NRVM were infected with increasing amounts of AdV-GILZ, which resulted in correspondingly increased levels of SGK1 and increased interaction between SGK1 and GILZ **(Figure S2E-G)**. GILZ also dose-dependently slowed the degradation rate of SGK1 (**Figure 4G & 4H)**. These findings indicated that GILZ dose-dependently bound to and protected SGK1 from degradation, further supporting the concept that it is the binding of GILZ to SGK1 that protects SGK1 from degradation. Lastly, to determine if the effects of GILZ on SGK1 degradation were mediated by affecting the ability of SGK1 to be recognized as an ERAD substrate by HRD1, we transfected NRVM with siRNAs targeting GILZ (siGilz) or HRD1 (siHrd1). While the degradation of SGK1 was enhanced by GILZ knockdown, this enhancement was lost upon HRD1 knockdown **(Figure 4I & 4J)**. Thus, GILZ binding to SGK1 protects SGK1 from HRD1-dependent degradation in cardiac myocytes.

**Figure 4.**
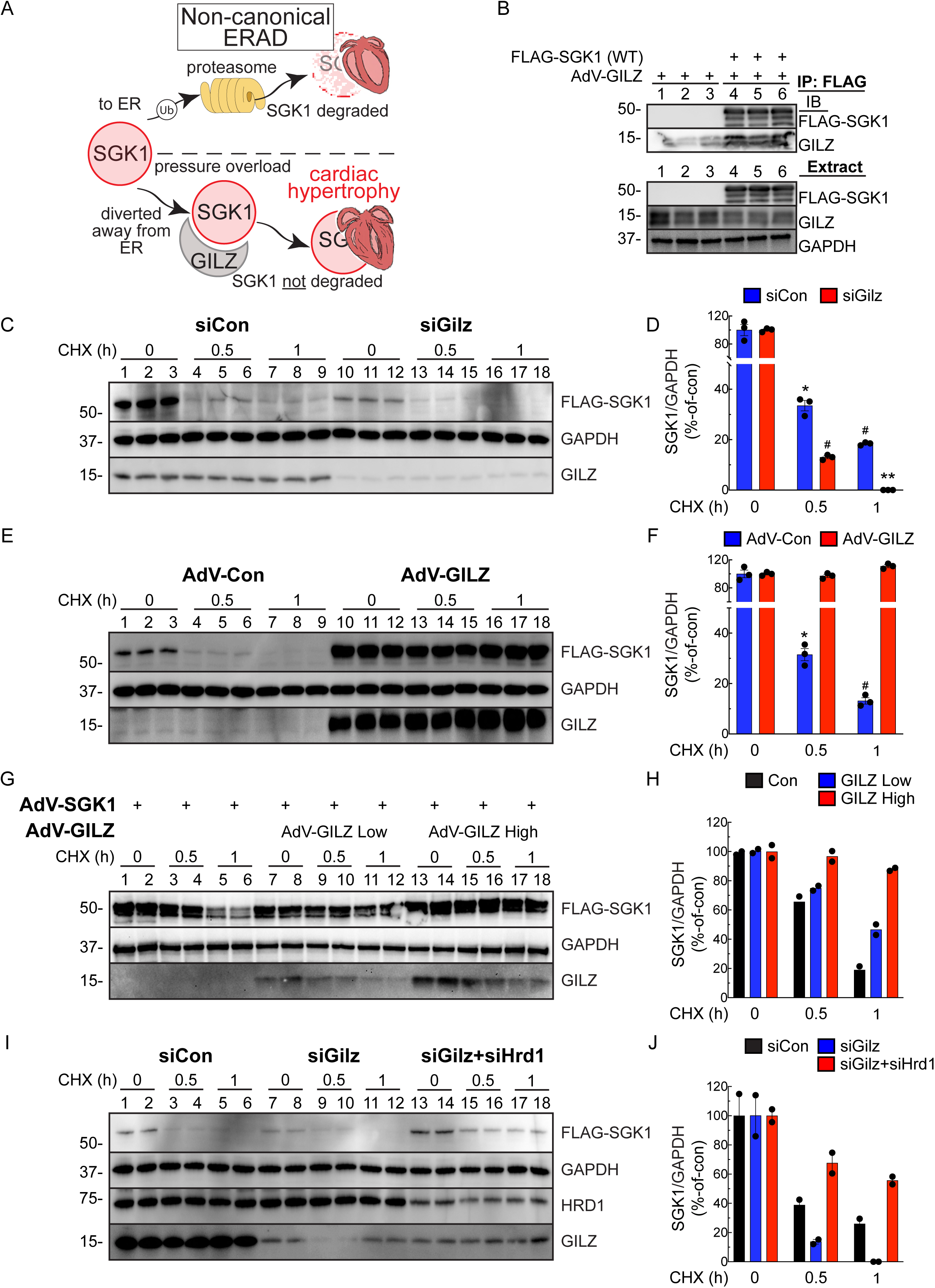
GILZ decreases the degradation of SGK1 by ERAD. (A) Schematic detailing the hypothesis that when GILZ diverts SGK1 away from degradation at the ER, it leads to pathologic cardiac hypertrophy. (B) IB of NRVM infected with AdV-GILZ and without or with AdV-FLAG-SGK1. Cell extracts were subjected to FLAG IP followed by SDS-PAGE and GILZ or FLAG IB. (C) IB of NRVM treated with siControl or siGilz, infected with AdV-FLAG-SGK1, and treated with phenylephrine (PE) for 48 hours. (E) IB of NRVM co-infected without or with AdV-GILZ along with AdV-FLAG-SGK1 and treated with PE for 48 hours. (G) IB of NRVM infected without or with increasing concentrations of AdV-GILZ and with AdV-FLAG-SGK1 and treated with PE for 48 hours. (I) IB of NRVM treated with siControl, siGilz, or siGilz and siHrd1, infected with AdV-FLAG-SGK1, and treated with PE for 48 hours. (D, F, H, J) Densitometry analysis of IB in panel C (D), panel E (F), panel G (H), or panel I (J) to determine degradation rate of FLAG-SGK1. Bar graph shows mean ± SEM; n=3 NRVM cultures repeated from at least two independent NRVM isolations per group. *, **, ^#^ p<0.01 versus respective control and statistically independent group across all cross-compared data as determined by ANOVA with Tukey’s multiple comparisons test.

### GILZ Protects SGK1 from HRD1-mediated Degradation but Does Not Disrupt HRD1-SGK1 Interaction

We next examined whether the protective effects of GILZ were due to its ability to disrupt the binding of SGK1 to HRD1, as would be the case if GILZ diverts SGK1 away from the ER. Accordingly, NRVM were infected with AdV-FLAG-SGK1 with or without AdV-GILZ, then subjected to FLAG IP followed by HRD1 IB. Surprisingly, the interaction between HRD1 and FLAG-SGK1 **(Fig. 5A, lanes 3 and 4 arrows, and 5B)** was actually increased by GILZ **(Fig. 5A, lanes 5 and 6 arrows, and 5B)**. Moreover, GILZ had no effect on SGK1 ubiquitylation **(Figure 5A, lanes 3, 4 vs 5, 6 UBQ, and 5B)**. Because of these unexpected findings, we examined the effects of GILZ on the interaction with Hrd1 and ubiquitylation of SGK1 with BZ treatment. Again, BZ treatment increased SGK1 levels **(Fig. 5C, “Extract” lanes 3, 4 vs 5, 6, and 5D)** indicating that in the absence of BZ, SGK1 is readily degraded in a proteasome-dependent manner. Moreover, addition of GILZ greatly decreased the effect of BZ on SGK1 **(Fig. 5C, “Extract” lanes 11, 12 vs 13, 14, and 5D)**, consistent with decreased proteasome-mediated degradation of SGK1 in the presence of GILZ. As expected, GILZ readily interacted with FLAG-SGK1 with or without BZ treatment migrating at both its molecular weight **(Figure 5C “IP; GILZ; 1”)** and as a macromolecular complex with a molecular mass approximating GILZ and SGK1 together **(Figure 5C “IP; GILZ; 2”)**. However, the BZ-dependent FLAG-SGK1 and HRD1 interaction, as well as SGK1 ubiquitylation were significantly decreased by AdV-GILZ in a dose-dependent manner **(Figure 5C “IP” lanes 5, 6 vs 13, 14, 5E, and 5F)**. Thus, increasing GILZ impairs BZ-dependent increases in the interaction of SGK1 with HRD1 as well as SGK1 ubiquitylation and proteasomal degradation, presumably by impairing SGK1 trafficking to the ER.

**Figure 5.**
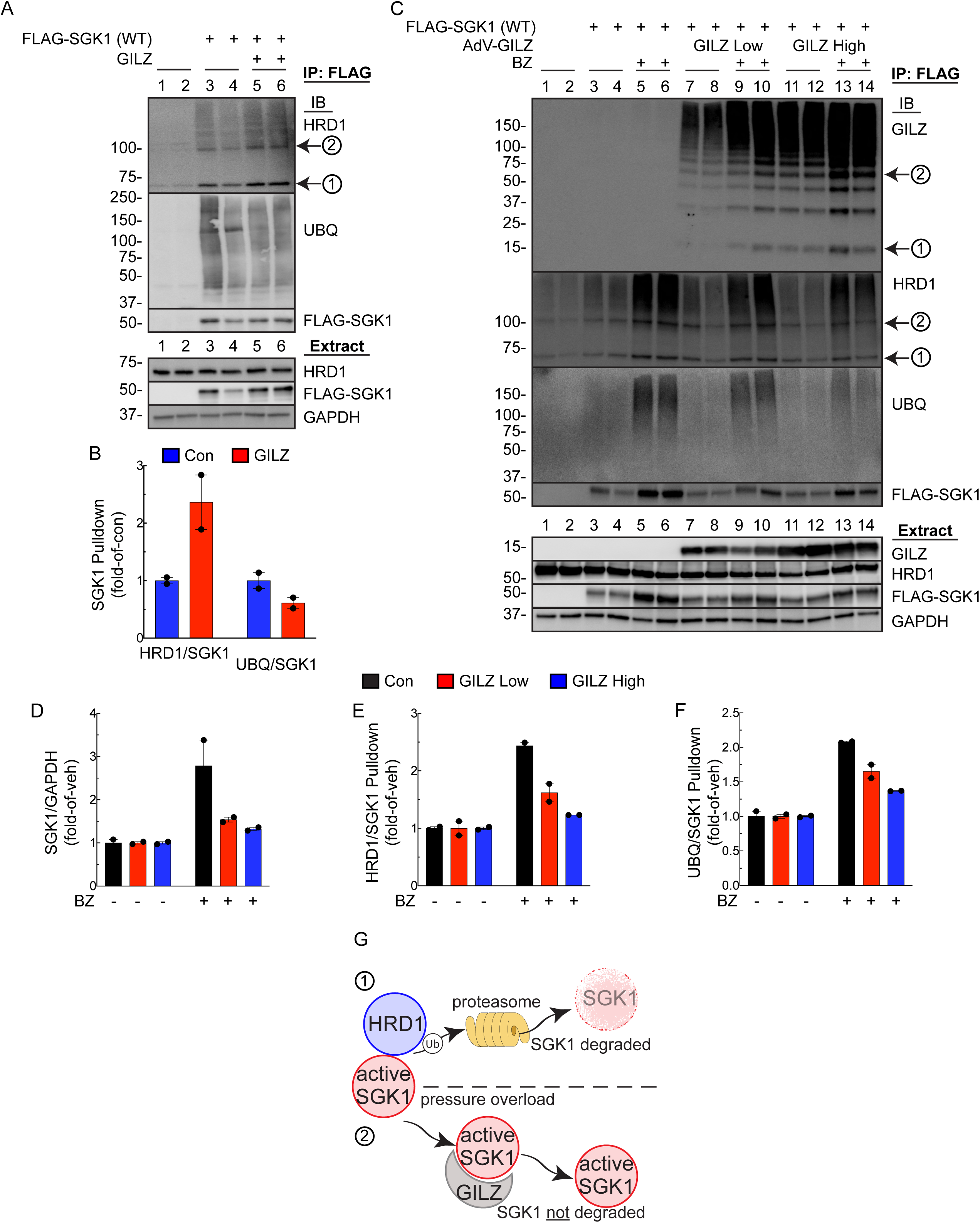
GILZ inhibits ubiquitylation of SGK1 by HRD1. (A) IB of NRVM infected without or with AdV-FLAG-SGK1 and AdV-GILZ. Cell extracts were subjected to FLAG IP followed by SDS-PAGE and HRD1, UBQ, or FLAG IB. (B) Densitometry quantifications of IB in panel A to analyze the HRD1 or UBQ interaction with SGK1 after FLAG IP. (C) IB of NRVM co-infected without or with AdV-FLAG-SGK1 along with increasing concentrations of AdV-GILZ and treated with BZ for 4 hours. Cell extracts were subjected to FLAG IP followed by SDS-PAGE and GILZ, HRD1, UBQ, or FLAG IB. Note that GILZ was detected at both its molecular weight (IP; GILZ; 1) and as a macromolecular complex with FLAG-SGK1 after FLAG IP (IP; GILZ; 2). (D – F) Densitometry quantifications of IB in panel C to analyze the expression of FLAG-SGK1 in the cell extract (D), or HRD1 (E) or UBQ (F) interaction with SGK1 after FLAG IP. (G) Schematic detailing the observation that GILZ binds to SGK1 as an active kinase to inhibit SGK1 degradation at the ER via HRD1.

Finally, we determined whether the kinase activity of SGK1 affects its interaction with GILZ. Similar to its ability to interact with HRD1, FLAG-SGK1^KD^ exhibited increased interaction with GILZ compared to FLAG-SGK1 or FLAG-SGK1^CA^ **(Figure S2H & S2I)**. This implies that while kinase-dead SGK1 can still bind to GILZ, SGK1 kinase activity is required for this next step in its proteasome-mediated degradation via ERAD and further implicates the kinase domain of SGK1 as potentially important in regulating the interaction with GILZ. Thus, in its active state, SGK1 disassociates from GILZ and is rapidly degraded in a HRD1-dependent manner **(Figure 5G “1”)**. However, increased GILZ expression, either during pressure overload or via adenoviral-mediated overexpression, is sufficient to inhibit SGK1 degradation via ERAD **(Figure 5G “2”)**.

### GILZ Promotes Hypertrophic Signaling in Cardiac Myocytes

To determine the functional effects of GILZ on SGK1 signaling and cardiac myocyte hypertrophy, NRVM were treated with the *a*1-adrenergic receptor agonist, phenylephrine (PE), which recapitulates much of the intracellular signaling during TAC-induced pressure overload. Coordinate with the ability of GILZ to increase SGK1 levels and signaling, GILZ knockdown decreased PE-mediated SGK1 signaling, as well as induction of cardiac pathology genes *Nppa* and *Nppb*, while AdV-GILZ increased these effects **(Figure 6A-D)**. To demonstrate whether the above effects of GILZ were mechanistically linked to SGK1, NRVM were transfected with siControl or siGilz and subsequently infected with AdV-FLAG-SGK1 or AdV-FLAG-SGK1^KD^. While GILZ knockdown abrogated PE-mediated SGK1 signaling and induction of *Nppa* and *Nppb*, these effects were reversed by ectopic expression of AdV-FLAG-SGK1 but, importantly, not AdV-FLAG-SGK1^KD^ **(Figure 6E & 6F)**.

**Figure 6.**
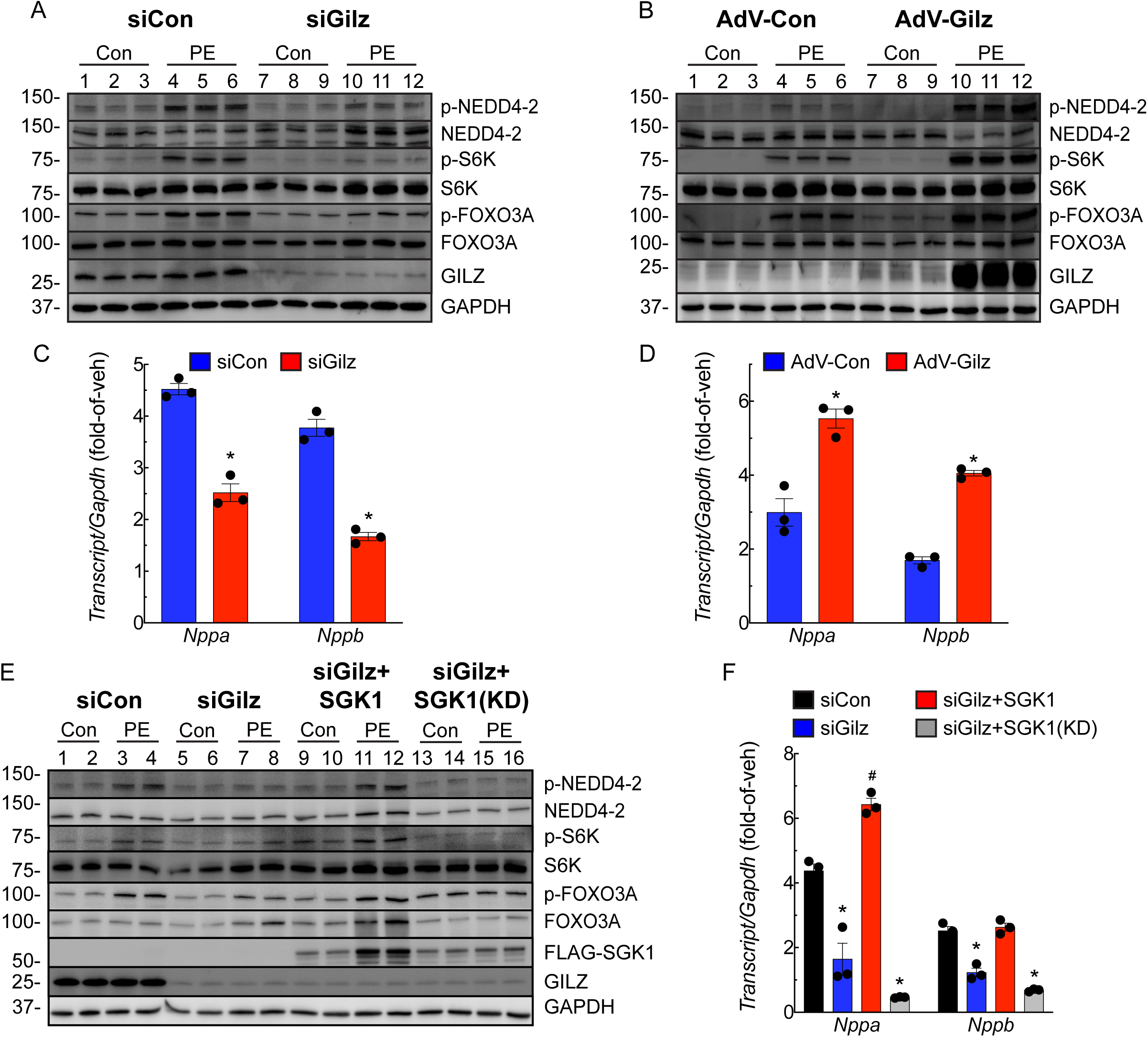
GILZ promotes hypertrophic signaling in cardiac myocytes. (A) IB of NRVM treated with siControl or siGilz and treated with PE for 48 hours for SGK1 phosphorylation targets. (B) IB of NRVM infected without or with AdV-GILZ and treated with PE for 48 hours for SGK1 phosphorylation targets. (C and D) qPCR for pro-hypertrophic markers *Nppa* and *Nppb* in NRVM transfected with siCon or siGilz (C), or infected with AdV-Con or AdV-Gilz (D) and treated with PE for 48 hours. Bar graph shows mean ± SEM; n=3 NRVM cultures repeated from at least two independent NRVM isolations per group. * p<0.01 versus respective vehicle and statistically independent group across all cross-compared data as determined by ANOVA with Tukey’s multiple comparisons test. (E) IB for SGK1 phosphorylation targets in NRVM transfected with siCon or siGilz and infected without or with AdV-FLAG-SGK1 or AdV-FLAG-SGK1^KD^ and treated with PE for 48 hours. (F) qPCR for *Nppa* and *Nppb* in NRVM transfected with siCon or siGilz and infected without or with AdV-FLAG-SGK1 or AdV-FLAG-SGK1^KD^ and treated with PE for 48 hours. Bar graph shows mean ± SEM; n=3 NRVM cultures repeated from at least two independent NRVM isolations per group. *, ^#^ p<0.01 versus respective vehicle and statistically independent group across all cross-compared data as determined by ANOVA with Tukey’s multiple comparisons test.

### A Synthetic Peptide Inhibits SGK1 and GILZ Binding

Our findings that the pro-hypertrophic roles for SGK1 in cardiac myocytes were enhanced via its interaction with GILZ suggested that if the binding of SGK1 to GILZ could be interrupted, SGK1 degradation might be promoted, which would subsequently decrease cardiac myocyte hypertrophy. As such, we explored ways to interrupt the interaction of SGK1 with GILZ. A previous report identified residues 122-157 in the catalytic domain of SGK1 as required for its binding to Importin-α in mammary epithelial tumor cells^21^. To explore the utility of disrupting the SGK1-GILZ interaction on SGK1-mediated cardiac hypertrophy, we made a synthetic peptide of SGK1 (122-157) to which the HIV Tat peptide was included to enhance cellular permeability^22^. Cardiac myocyte uptake was visualized via immunocytofluorescence after treatment of AMVM with a FITC-conjugated form of the SGK1 peptide, where the SGK1 peptide adopted a cytosolic and ER localization characteristic of SGK1 **(Figure 7A)**. Remarkably, the SGK1 peptide significantly decreased cardiac myocyte hypertrophy in a dose dependent manner after PE treatment of AMVM, in vitro **(Figure 7B)** and also increased the degradation of endogenous SGK1 after CHX treatment in AMVM **(Figure 7C & 7D)**. Importantly, no cell death was observed with any dose of the SGK1 peptide.

**Figure 7.**
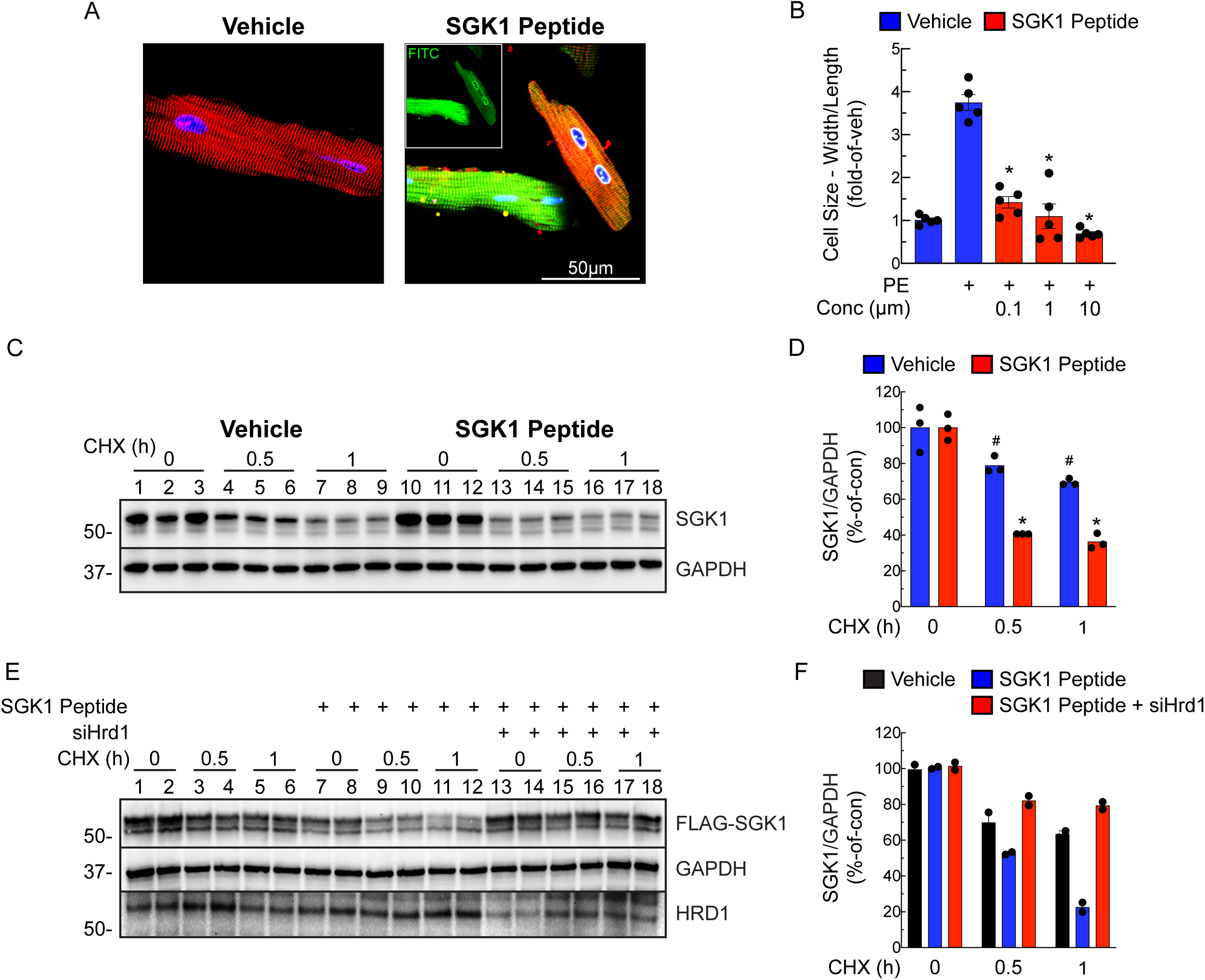
An SGK1 peptide increases SGK1 degradation and hypertrophic signaling. (A) Representative immunocytofluorescence of FITC (green), α-Actinin (red), and DAPI (blue) in AMVM isolated from mouse hearts 24 hours after venous administration of vehicle or a FITC-conjugated form of the SGK1 peptide. (B) Quantification of cell size of AMVM treated without or with the SGK1 Peptide and PE for 24 hours. Bar graph shows mean ± SEM; n=5 mice per group with a minimum of 25 AMVM/mouse. * p<0.01 versus vehicle as determined by ANOVA with Tukey’s multiple comparisons test. (C) IB of AMVM treated without or with the SGK1 Peptide for 24 hours. (D) Densitometry analysis of IB in panel B to determine degradation rate of SGK1. Bar graph shows mean ± SEM; n=3 mice per group. *, ^#^ p<0.01 versus respective vehicle and statistically independent group across all cross-compared data as determined by ANOVA with Tukey’s multiple comparisons test. (E) IB of NRVM treated with siControl or siHrd1, infected with AdV-FLAG-SGK1, treated without or with the SGK1 Peptide, and treated with PE for 48 hours. (F) Densitometry analysis of IB in panel H to determine degradation rate of FLAG-SGK1.

Mechanistically, to determine whether the effects of the peptide on increasing SGK1 degradation involved ERAD, we transfected NRVM with siControl or siHrd1 and subjected them to a CHX chase with or without pretreatment with the SGK1 peptide. Here, the SGK1 peptide increased the degradation rate of FLAG-SGK1 after CHX treatment in a HRD1-dependent manner **(Figure 7E & 7F)**. Thus, a synthetic mimetic of the catalytic domain of SGK1 (SGK1 peptide) that interacts with GILZ can promote the proteasome-mediated degradation of SGK1.

Finally, given the efficacy of the SGK1 peptide for inhibiting cardiac myocyte hypertrophy, in vitro, we assessed its therapeutic potential when administered to mice in a mouse model of cardiac hypertrophy. As shown in **Figure 8A**, mice were subjected to sham or TAC surgeries and randomly assigned to one of three treatment groups in which they received daily intraperitoneal injections of either a scrambled control peptide, the SGK1 peptide, or a delayed administration of the SGK1 peptide that started 2 weeks after TAC, a time when early signs of cardiac remodeling and functional deficits are observed. IB of LV extracts demonstrated that while TAC increased SGK1 expression, this was blunted by both treatment groups receiving the SGK1 peptide **(Figure 8B)**. Coordinate with decreased SGK1 expression, gravimetric analysis at the 6 week terminal timepoint demonstrated that, remarkably, both treatment groups receiving the SGK1 peptide had reduced cardiac hypertrophy **(Figure 8C)**. Cardiac structural and functional analyses via echocardiography demonstrated that compared to sham, mice subjected to TAC and the control peptide had impaired ejection fraction (EF), global longitudinal strain (GLS), and diastolic performance (E/e’), LV dilatation (LVIDd) and overt cardiac remodeling (LVRI) as shown in **Figure 8D-H**. Importantly, administration of the SGK1 peptide conferred protection against all of these pathological morphological and functional alterations in response to TAC **(Figure 8D-H)**. Finally, chronic treatment with the SGK1 peptide showed no overt signs of systemic toxicity implying that it is well tolerated **(Figure S3A & S3B)**.

**Figure 8.**
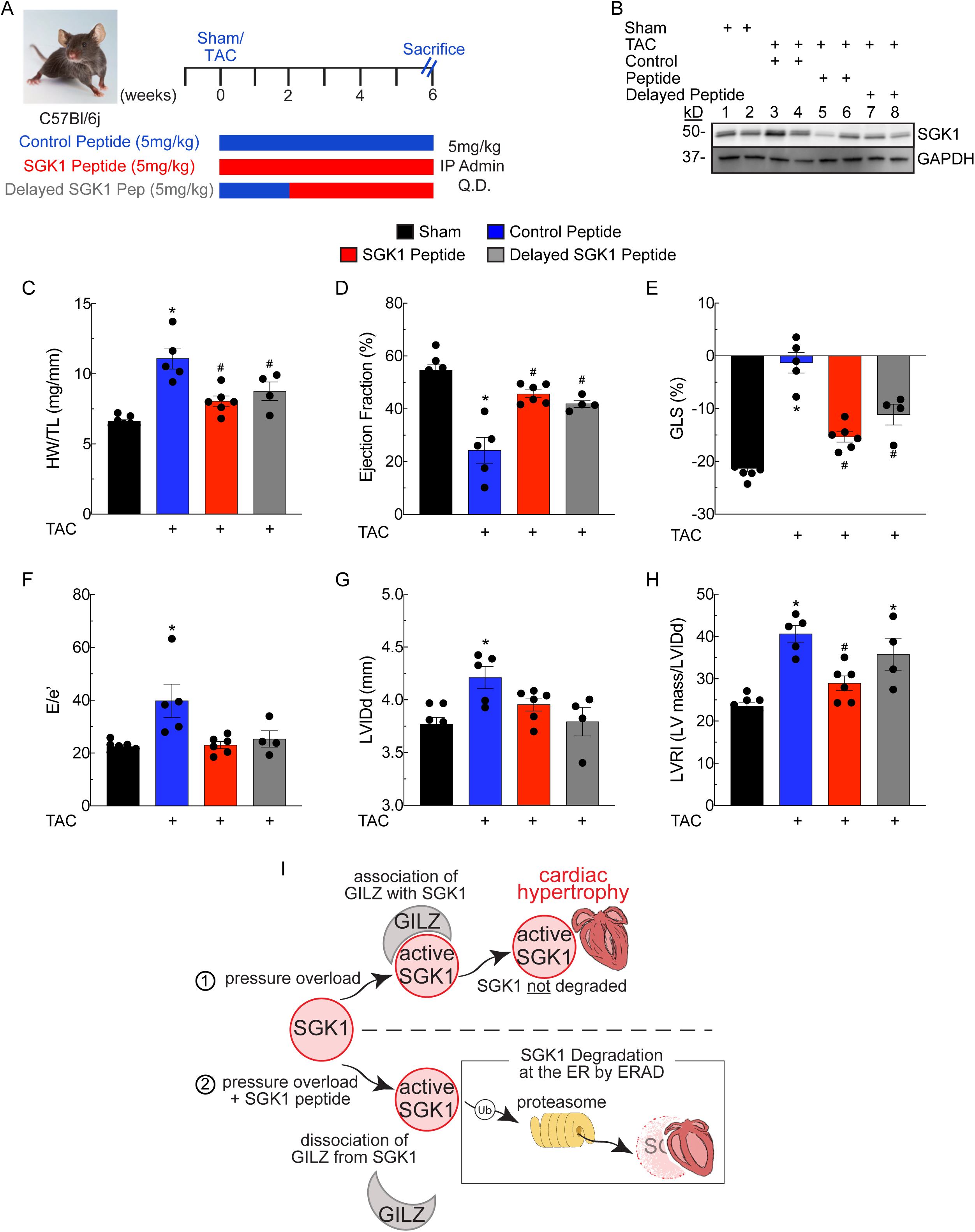
An SGK1 peptide protects against pathologic cardiac hypertrophy. (A) Experimental schematic of control or SGK1 peptide administration and cardiac function analysis by echocardiography after sham or TAC. (B) IB of LV extracts for SGK1 following the experiment paradigm shown in panel A. (C) Gravimetric measurement ratio of HW/TL 6 weeks after sham or TAC. (D – H) Echocardiographic parameters 6 weeks after sham or TAC of ejection fraction (D), global longitudinal strain, GLS (E), Pulsed wave and tissue Doppler at the mitral annulus, E/e’ (F), left ventricular internal diameter during diastole, LVIDd (G), and LV remodeling index (H). Bar graph shows mean ± SEM; n=4-6 mice per group. * and # p<0.01 versus respective sham and statistically independent group across all cross-compared data as determined by ANOVA with Tukey’s multiple comparisons test. (I) Schematic detailing the conclusion that the SGK1 peptide inhibits the interaction of SGK1 with GILZ which subsequently leads to the proteasome-mediated degradation of SGK1 and protects against pathologic cardiac hypertrophy.

## Discussion

SGK1 was initially discovered in cancer cells for its growth-promoting effects^23^ and thus, a potential target for cancer treatments^24^. Since then it has been shown that SGK1 is expressed ubiquitously^25^ and is involved in immune responses, inflammatory fibrosis in the lung, liver and kidney, cardiac metabolism, reduction of cardiac ischemia reperfusion and enhancing mitochondrial function^17^. In the heart, SGK1 contributes to fibrosis and vascular smooth muscle activity^26^. However, while there are few reports concerning roles for SGK1 in the settings of cardiac hypertrophy and related heart failure, among the first of such reports was a study showing that SGK1 is activated in isolated cardiac myocytes treated with phenylephrine, as well as in the hearts of mice subjected to pressure overload^27^. In that same study, it was shown that in cultured cardiac myocytes, constitutively active SGK1 induces hypertrophic growth and inhibits apoptosis. In another study it was shown that glucocorticoids and phenylephrine synergize to activate SGK1 and consequent hypertrophy in cultured cardiac myocytes^28^, which is consistent with initial reports that SGK1 can be activated by glucocorticoids^23^. These findings are also consistent with increased levels of glucocorticoids and catecholamines in the pathogenic heart, in vivo^29^. In mice SGK1 can impact NaV1.5 ion channel activity resulting in arrhythmia and subsequent ventricular remodeling^30^. Moreover, a novel class of SGK1 inhibitors identified using computer-aided drug discovery coupled with in vitro kinase assays, can reverse these effects of SGK1 on NaV1.5 and normalize action potential duration in iPSC-cardiomyocytes from a patient with Long QT3 syndrome^31^. Intriguingly, extracts of *Rhodiola rosea* (Ext.R), a root with a long history of use in traditional medicine, including relieving the symptoms of ischemic heart disease^32^, can inhibit SGK1 and decrease pressure overload- and isoproterenol-induced cardiac hypertrophy in mice^33^, although it was not shown whether it is via inhibiting SGK1 that the Ext.R exerts these effects on the heart.

While these studies support potential roles for SGK1 in cardiac hypertrophy, prior to our study here, it was not known whether endogenous SGK1 is required for cardiac hypertrophy, nor whether proteasome-mediated SGK1 degradation regulates SGK1 levels and, thus, its pro-growth effects in the heart. Accordingly, we began by showing that deletion of endogenous SGK1 in mice in cardiac myocytes decreases pathological cardiac hypertrophy, and that overexpression of kinase active SGK1 augments hypertrophy, while kinase dead SGK1 does not, demonstrating that it is the kinase activity of SGK1 that mediates heart growth. Extending our studies further mechanistically, we showed that SGK1 is ubiquitylated by the ER transmembrane ubiquitin ligase, HRD1, and that subsequent proteasome-mediated degradation of SGK1 by HRD1-assisted ERAD, define a major mechanism by which the growth-promoting effects of SGK1 in the heart are regulated. It had previously been shown in renal epithelial cells that SGK1 can interact directly with GILZ, and that this interaction decreases SGK1 ubiquitylation, thus decreasing SGK1 degradation, which increases the ability of SGK1 to upregulate the levels of ENaC in the kidney^20, 34^. Here, we found that by interacting physically with SGK1, GILZ protects SGK1 from HRD1-mediated ubiquitylation and subsequent proteasome mediated degradation, which potentiates the growth-promoting effects of SGK1 in the heart. We leveraged these findings to design a peptide that mimics a 30 amino acid region of SGK1 that we believe to be required for its binding to GILZ; the peptide effectively disrupted the SGK1-GILZ interaction, leading to increased SGK1 degradation and, thus, decreased pathological hypertrophy, supporting the therapeutic potential of targeting the SGK1-GILZ-HRD1 axis for heart failure **(Fig. 8I)**.

Additionally, our studies revealed new mechanistic details about the physical and functional interactions of the members of this axis. For example, we found that in cardiac myocytes, SGK1 ubiquitylation and proteasome-mediated degradation require HRD1. While HRD1-mediated ubiquitylation of SGK1 had also been seen in renal epithelial cells, other E3 ubiquitin ligases that are not known to participate in ERAD, e.g. CHIP, have been shown to ubiquitylate SGK1 and to foster its’ degradation^34^. Moreover, in the same cell type it was shown that SGK1 localization to the ER decreased its degradation, while localization to the plasma membrane increased ubiquitylation and proteasome mediated degradation^35^. Thus, it is probable that the trafficking of SGK1 to different cellular locations, coupled with varied effects the locations have on its degradation, may differ by cell type. Here, we saw that while GILZ disrupts SGK1 ubiquitylation by HRD1 and subsequent proteasome-mediated degradation, GILZ does not disrupt the binding of SGK1 to HRD1. Thus, it seems possible that GILZ binding to SGK1 affects how it interacts with members of the ERAD machinery in ways that render SGK1 less susceptible to ubiquitylation. Moreover, while SGK1 can be rapidly degraded when not bound to GILZ, and GILZ is slowly degraded when not bound to SGK1, we found that when SGK1 and GILZ interact, they affect each other’s degradation rate, such that SGK1 bound to GILZ takes on GILZ’s more slowly degraded property, while GILZ bound to SGK1 takes on SGK1’s more rapidly degraded property. Finally, in addition to finding that SGK1-mediated cardiac hypertrophy depends on its kinase activity, which was expected, we showed that proteasome-mediated SGK1 degradation is also dependent upon its kinase activity, although this has previously been shown for SGK1, as well as other kinases^18^.

Much remains to be understood about functions for SGK1 in cardiac myocytes, such as whether its expression and activity are regulated at the translational level. For example, studies in other cell types have shown that a single SGK1 mRNA produces isoforms of SGK1 with different N-termini owing to alternative translation initiation sites. The long isoforms, 49 and 47 kDa, are the most abundant, localize to the ER membrane, exhibit rapid turnover, their expression is decreased by ER stress, activate the epithelial sodium channel (ENaC) and translocate FoxO3a transcriptional factors from the nucleus to the cytoplasm. The short isoforms, 45 and 42 kDa, localize to the cytoplasm and nucleus, exhibit long half-lives and phosphorylate glycogen synthase kinase-3β. These data indicate that the distribution of SGK1 to different cellular compartments is key to providing functional its specificity^36^. Additional questions about SGK1 revolve around how its binding to other proteins, such as GILZ, regulate its location and thus its degradation. We found it intriguing that in cardiac myocytes SGK1 localizes to the ER where HRD1, which in most cell types examined, participates in ERAD-mediated degradation of misfolded ER proteins, participates in its degradation, as in this case, SGK1 is not a misfolded ER protein. This interesting non-canonical role for HRD1 in cardiac myocytes aligns well with our previous study showing that HRD1 overexpression decreases pressure overload-induced cardiac hypertrophy in mice^11^. We anticipate that our increased understanding of the SGK1-GILZ-HRD1 axis in the heart, coupled with our design of a highly specific peptide that targets the SGK1-GILZ interaction to decrease SGK1 levels may contribute to the future development of highly selected therapeutics for pathological cardiac hypertrophy and perhaps other cardiac pathologies.

## Acknowledgements, Sources of Funding and Disclosures

## a) Acknowledgements

We acknowledge Ms. Bernadine Sadauskas and Ms. Tina Allen for excellent administrative support of the University of Arizona College of Medicine – Phoenix Translational Cardiovascular Research Center.

## Supplemental Material

Supplemental Methods

Tables S1 – S4

Supplemental Figure Legends

Figures S1 – S3

## Non-standard Abbreviations

AAV9: adeno-associated virus serovar 9
AMVM: adult mouse ventricular myocyte
Atp2a2: ATPase sarcoplasmic/endoplasmic reticulum Ca2+ transporting 2 (SERCA2)
BZ: bortezomib
CHX: cycloheximide
cMRI: cardiac magnetic resonance imaging
Col1a1: collagen type I alpha 1 chain
ER: endoplasmic reticulum
ERAD: endoplasmic reticulum associated degradation
FLAG: FLAG epitope
GILZ: glucocorticoid-induced leucine zipper
HF: heart failure
HRD1: HMGCoA reductase 1
LV: left ventricle
mTORC1: mammalian target of rapamycin complex 1
Myh7: myosin heavy chain 7
NEDD4-2: neural precursor cell-expressed developmentally downregulated gene 4
NRVM: neonatal rat ventricular myocyte
PE: phenylephrine
PPI: protein-protein interaction
SGK1: serum/glucocorticoid regulated kinase 1
SGK1^CA^: serum/glucocorticoid regulated kinase 1 constitutively active mutant
SGK1^KD^: serum/glucocorticoid regulated kinase 1 kinase dead mutant
TAC: transverse aortic constriction

